# A dual-metabolic chromaffin state dictates angiocrine and ECM communication in SDHB-deficient pheochromocytoma/paraganglioma

**DOI:** 10.64898/2026.12.09.772522

**Authors:** Dong Cui, Xiang-Yu Ma, Yuan Kong, Hao Yu

## Abstract

**Background:** Pheochromocytomas and paragangliomas (PCPG, also abbreviated PPGL) driven by SDHB loss carry the highest metastatic risk among genotype-defined subtypes, yet the cellular states and intercellular programs that execute metastasis remain unresolved at single-cell resolution.

**Methods:** We integrated the two largest PCPG single-nucleus resources (38 samples, 185,054 nuclei) and analyzed the chromaffin-lineage compartment (156,573 nuclei) for copy-number (inferCNV), metabolic-state, regulon (SCENIC) and ligand–receptor (LIANA) programs, projecting signatures onto three bulk cohorts (TCGA-PCPG, n = 179; GSE249273, n = 53; GSE19422, n = 84), matched 450K methylation and reverse-phase protein array data (n = 80).

**Results:** Copy-number analysis confirmed malignant identity (SDHB metastases vs primaries CNV burden, P = 0.082). Chromaffin cells spanned a hypoxia–OXPHOS continuum; a metabolically hybrid “dual-high” state was biased toward SDHx tumors (median 3.6% vs 0.3%, P = 0.089), with higher, heterogeneous abundance in SDHB metastases (12.7% vs 3.5%, P = 0.66). SIRT6, ARNT (HIF1β), PHOX2B and CEBPD emerged as the top SDHB-specific regulons. Dual-high cells showed strengthened angiocrine output to endothelium (ADM–RAMP2, VEGFB–KDR); collagen–integrin output (COL14A1–ITGA10) peaked in dual-high-rich metastases. The axis and signature validated across cohorts (TCGA C1 vs C2, P = 8.9×10^-15^; GSE249273 FDR < 10^-4^; GSE19422 ρ = 0.61), with 29 and 32 regulon programs replicated. Communication strength tracked dual-high abundance—a dosage relationship confirmed in three bulk cohorts (ρ = 0.49–0.69), at protein level (caveolin-1, ρ = 0.56) and against CpG-island hypermethylation (ρ = 0.46); dilution titration set the bulk detection limit at ≈2% (signature) and ≈15% (axis).

**Conclusions:** Angiocrine and ECM–integrin communication in PCPG is the output of a minority, SDHx-biased dual-metabolic chromaffin state and scales with its abundance rather than metastatic status per se; metastases carry more of it on average, with wide heterogeneity. This cell-state dosage model explains the failure of bulk expression classifiers and nominates COL14A1–ITGA10 and ADM–RAMP2 as druggable entry points.

## 1. Introduction

Pheochromocytomas and paragangliomas (PCPG, also abbreviated PPGL) are neuroendocrine tumors of chromaffin-cell origin [1,2] with the highest burden of heritable predisposition among human cancers [3,4,5]. Their molecular taxonomy is dominated by driver genotype: the Cancer Genome Atlas defined pseudohypoxic (SDHx [6], VHL, EPAS1 [7]), kinase-signaling (RET, NF1, TMEM127 [8], MAX [9], HRAS) and Wnt-altered (MAML3, CSDE1) clusters [10,11]. Among these, SDHB-deficient tumors account for the majority of metastatic cases [12,13], through a mechanism rooted in metabolism [14,15]: succinate accumulation inhibits 2-oxoglutarate-dependent dioxygenases, stabilizing HIF-α [16,17,18], inhibiting TET-family DNA demethylases [19] and imposing a hypermethylator phenotype [20].

Two recent single-nucleus atlases have begun to chart PCPG cellular composition: the Zethoven cohort linked disease subtypes to microenvironment composition, and the Flynn cohort profiled SDHB-deficient primary tumors and metastases [21,22]. However, both studies were primarily descriptive at the level of cell atlases; the regulatory drivers of malignant-cell states and the ligand–receptor programs connecting them to the microenvironment have not been systematically dissected. In a companion bulk-transcriptome study [23], we found that primary-tumor expression signatures capture genotype, yet a rigorously validated diagnostic signature could not discriminate the GDC ‘malignant’ label (AUC = 0.52), and we explicitly declined to make metastasis-prediction claims—suggesting that the metastatic program may be confined to a minority malignant-cell state invisible to bulk averaging [24].

Here we integrate both single-nucleus cohorts to (i) define the metabolic-state continuum of malignant chromaffin cells, (ii) infer the transcription-factor regulons that drive genotype-specific and metastasis-associated states, and (iii) map the cell–cell communication axes connecting these states to the tumor microenvironment, with validation across three independent bulk cohorts, matched DNA methylation and an orthogonal protein layer (Figure 1).

**Figure 1.**
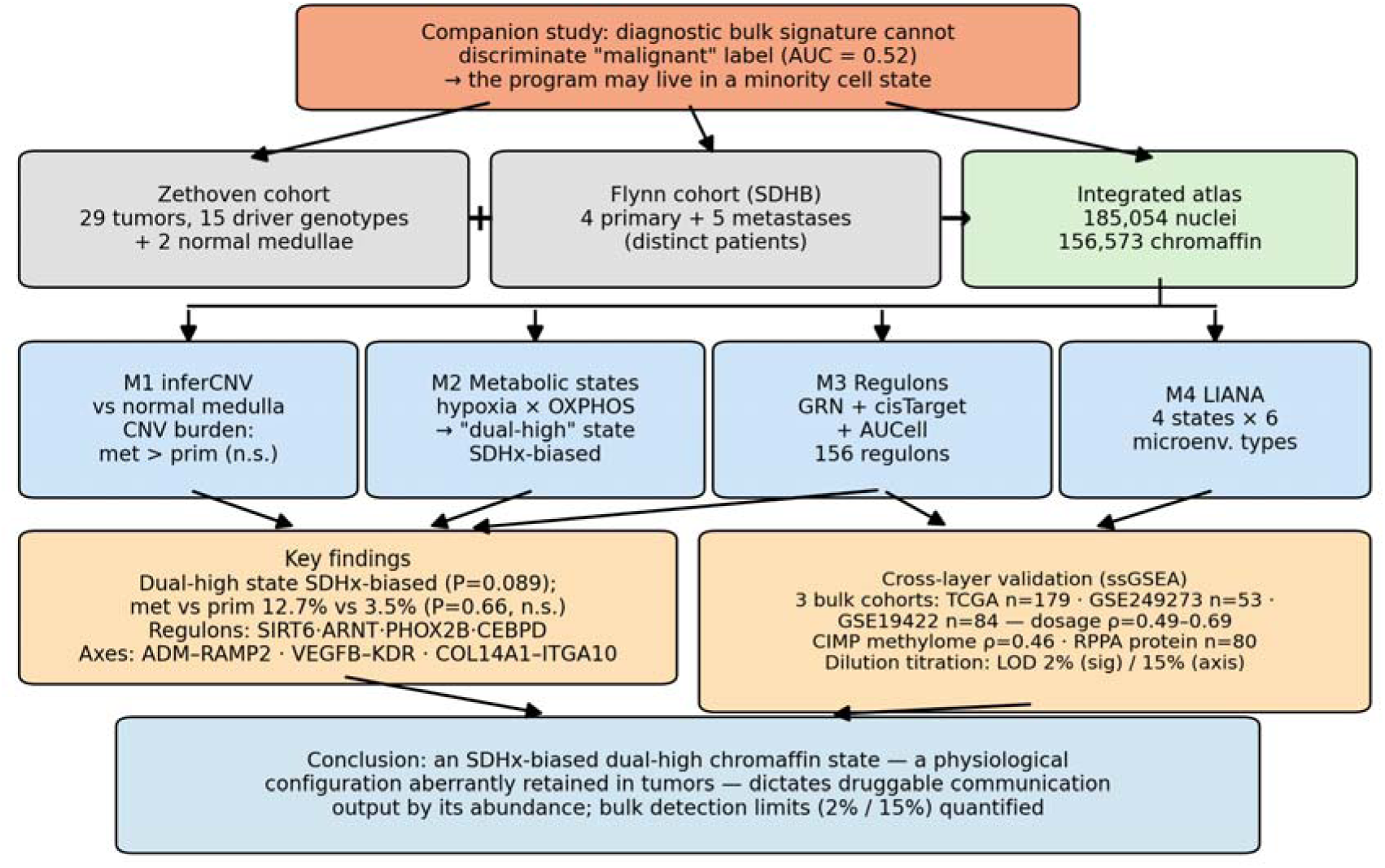
Study design and analysis workflow. The two largest PCPG single-nucleus RNA-seq resources (Zethoven cohort: 29 tumors spanning 15 driver genotypes plus 2 normal adrenal medullae; Flynn cohort: 4 SDHB-deficient primary tumors and 5 metastases) were integrated into a 185,054-nucleus atlas (156,573 chromaffin nuclei). Four analysis modules: M1, copy-number inference (inferCNV) against normal medulla; M2, Hallmark hypoxia/OXPHOS module scoring defining a dual-high metabolic state; M3, gene-regulatory-network inference (gradient-boosting GRN, cisTarget motif pruning, AUCell; 156 regulons); M4, ligand–receptor communication analysis (LIANA) between four metabolic states and six microenvironment cell types. Key signatures were projected by ssGSEA onto three bulk cohorts (TCGA-PCPG, n = 179; GSE249273, n = 53; GSE19422, n = 84), coupled to TCGA 450K methylation (CIMP) and RPPA proteomics (n = 80), and stress-tested by in-silico dilution titration.

## 2. Results

### 2.1 A 38-sample single-nucleus atlas resolves the malignant chromaffin compartment of PCPG

We integrated the two largest single-nucleus RNA-seq resources for pheochromocytoma/paraganglioma (PCPG): the Zethoven cohort (29 tumors spanning 15 driver genotypes plus 2 normal adrenal medullae) and the Flynn cohort of SDHB-deficient tumors (4 primary tumors and 5 metastases, all from distinct patients), yielding 185,054 high-quality nuclei, of which 156,573 were chromaffin-lineage cells (149,521 tumor-derived, 7,052 from normal adrenal medulla) and 28,481 were microenvironment cells (endothelial, fibroblast, macrophage, T/NK, Schwann-cell-like [SCLC] and smooth-muscle cells). Because chromaffin identity in tumor tissue cannot be assumed from clustering alone, we verified the malignant nature of the tumor-derived chromaffin compartment by inferring copy-number variation (inferCNV) against the two normal medullae (7,052 nuclei). Every tumor sample carried a distinct CNV profile (per-sample mean CNV score 0.0088–0.0214 vs 0.0084–0.0090 in normal medulla; Figure 2A), including the expected chromosome 1p loss in SDHB-deficient tumors. Notably, SDHB metastases carried a higher genome-wide CNV burden than SDHB primary tumors (median 0.0170 vs 0.0136, P = 0.082; Figure 2B, Supplementary Table S7), consistent with ongoing chromosomal instability along metastatic progression.

**Figure 2.**
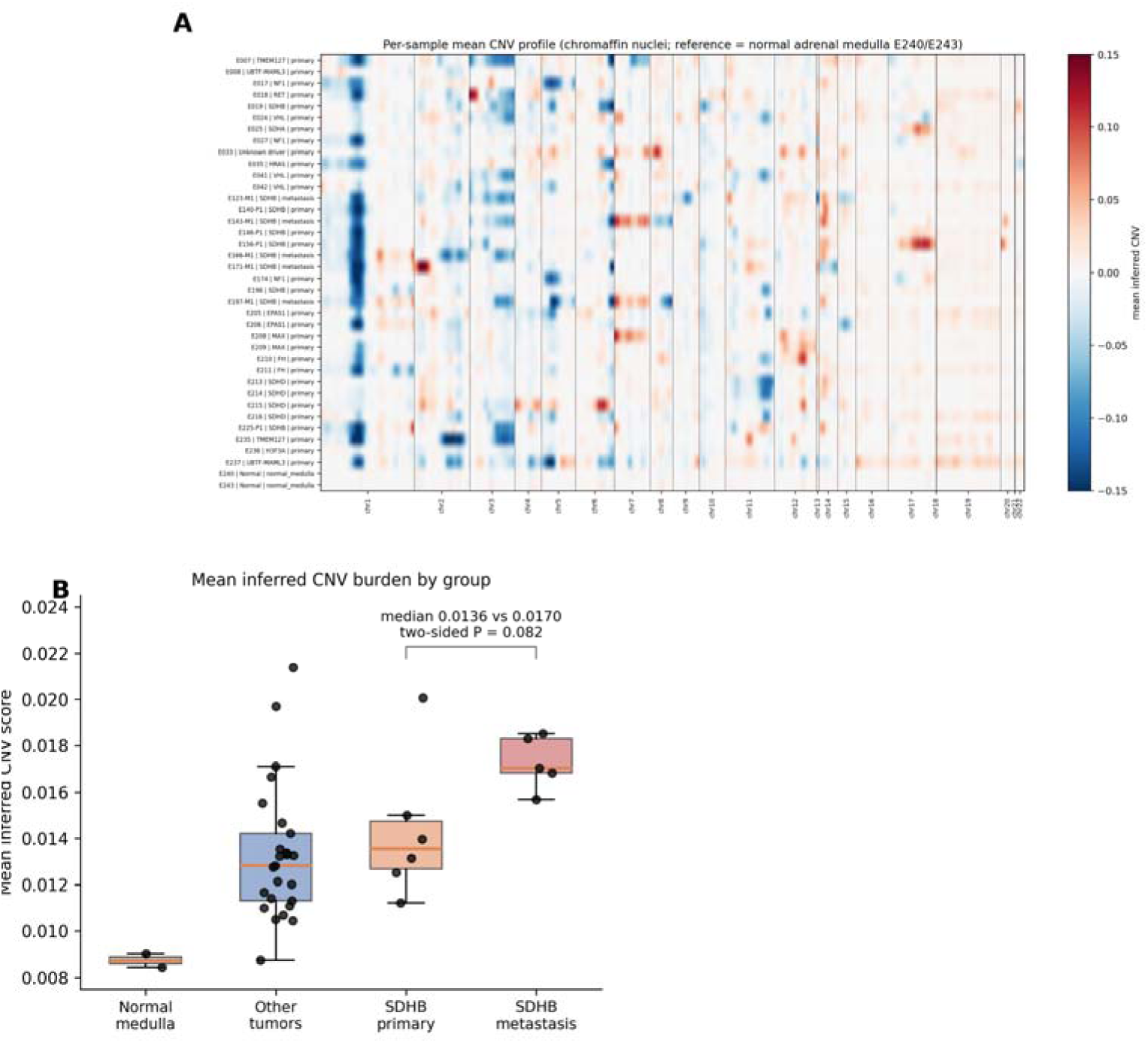
Copy-number analysis of the chromaffin compartment. (A) Per-sample mean inferred CNV profiles of chromaffin nuclei (reference: normal adrenal medulla samples E240/E243); vertical lines mark chromosome boundaries. Note chromosome 1p loss in SDHB-deficient tumors. (B) Per-sample mean CNV burden by group. SDHB metastases vs SDHB primaries: median 0.0170 vs 0.0136, two-sided Mann–Whitney P = 0.082.

### 2.2 A hypoxia–OXPHOS metabolic continuum exposes a metabolically hybrid “dual-high” chromaffin state biased toward SDHx tumors

Scoring every chromaffin nucleus for Hallmark Hypoxia and Oxidative Phosphorylation modules [25] revealed a continuous metabolic landscape rather than discrete states (Figure 3A). Internal controls behaved as expected: VHL-mutant tumors occupied the hypoxic extreme and kinase-signaling tumors (RET/NF1/HRAS/TMEM127) the OXPHOS extreme, consistent with the genetically determined metabolic wiring of inherited PCPG [26], validating the scoring (Figure 3B). Cells simultaneously in the top quartile of both modules were designated a “dual-high” state (n = 15,260 nuclei; 4,587 differentially expressed marker genes at adj. P < 0.05 and logFC > 0.5, including CALCA, PAX3, PRRX1, SCGN and TERT; after removing immunoglobulin, non-chromaffin lineage, mitochondrial, ribosomal and uncharacterized transcripts and requiring detection in ≥10% of dual-high nuclei at ≥2-fold the detection rate of other chromaffin cells, 902 markers remained, of which the top 50 by logFC formed the bulk-projection signature; Supplementary Table S2). The dual-high state was biased toward SDHx-deficient tumors (median 3.6% vs 0.3% of chromaffin nuclei in non-SDHx tumors; two-sided P = 0.089), though not exclusive to them: normal adrenal medulla carried sizeable dual-high fractions (11–18%; group-level comparison in Supplementary Figure S2), plausibly reflecting physiological co-activation of both programs in well-oxygenated, highly respiring healthy tissue, and one TMEM127-mutant primary tumor (E235) reached 47.6% (Figure 3C; per-sample state composition for all 38 samples in Supplementary Figure S1). Within SDHB tumors, metastases showed a higher median dual-high fraction than primary tumors (median 12.7% vs 3.5%, n = 5 vs 6), but with substantial inter-sample heterogeneity—one primary tumor (E156-P1) reached 63.7% whereas one metastasis (E143-M1) carried only 0.1%—and the comparison did not reach significance (two-sided Mann–Whitney P = 0.66; Figure 3D). The dual-high state is therefore a metabolically hybrid, SDHx-biased chromaffin subpopulation whose abundance is a candidate—though not established—correlate of metastatic behavior; its metastatic relevance is more firmly supported by the communication programs it executes (see 2.4). To test whether this hybrid state is more than an additive superposition of the two single-program states, we contrasted dual-high nuclei against hypoxic-only and OXPHOS-only nuclei: 2,678 genes were significantly up-regulated in dual-high cells relative to both single-program states (adj. P < 0.05 and logFC > 0.25 in both contrasts), and these dual-high-specific genes were most strongly enriched for myc targets v1 (fdr = < 1×10 ¹ ), mtorc1 signaling (fdr = < 1×10 ¹ ), oxidative phosphorylation (fdr = < 1×10 ¹ ) (Supplementary Table S18).

**Figure 3.**
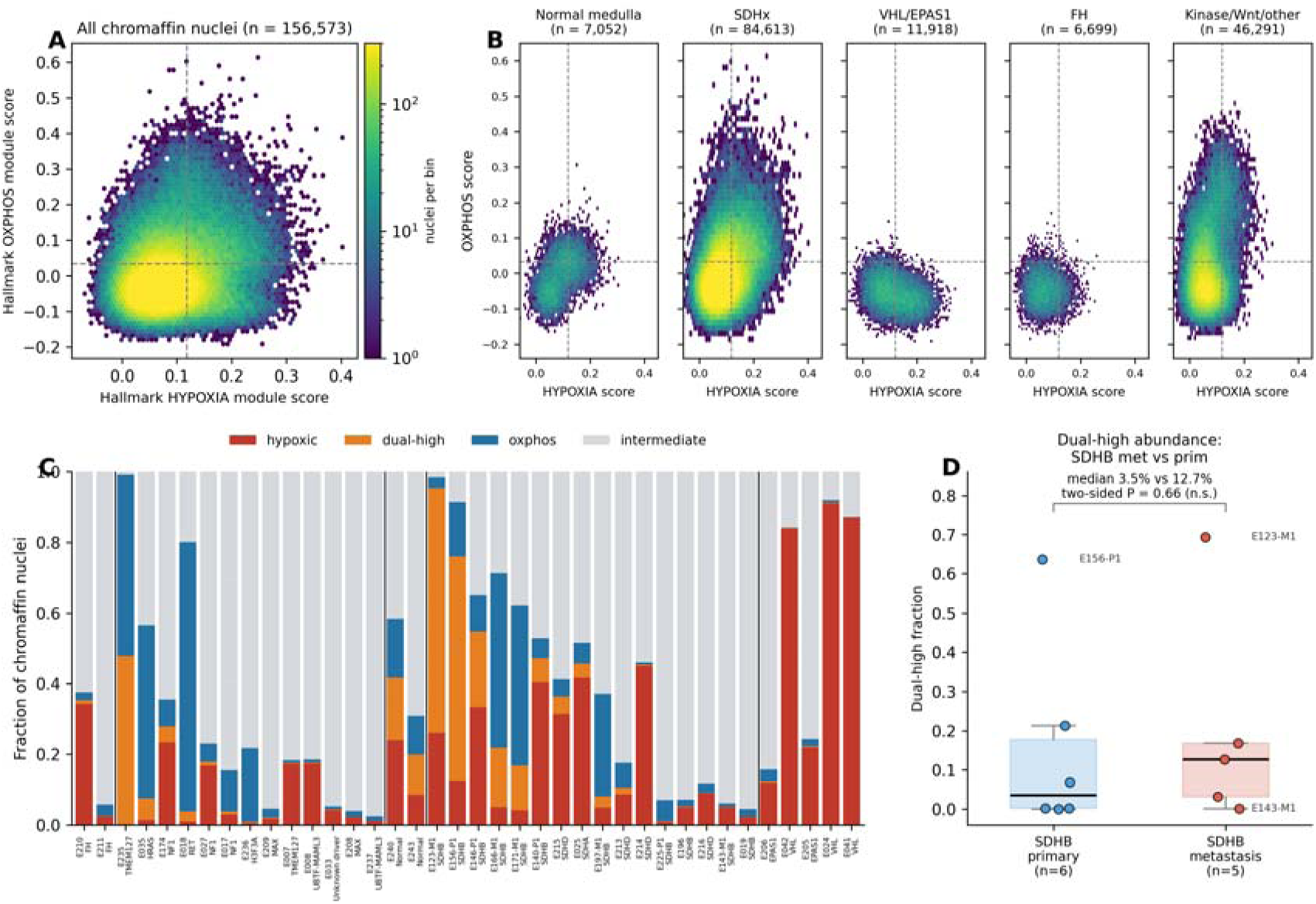
The hypoxia–OXPHOS metabolic continuum and the dual-high state. (A) Density of all 156,573 chromaffin nuclei along Hallmark HYPOXIA and OXPHOS module scores; dashed lines mark the 75th-percentile thresholds defining the dual-high state. (B) The continuum stratified by genotype group (dashed lines as in A). (C) Per-sample metabolic-state composition across all 38 samples, grouped by driver-genotype class (vertical separators). (D) Dual-high fraction in SDHB primaries (n = 6) vs metastases (n = 5): median 3.5% vs 12.7%, two-sided Mann–Whitney P = 0.66; extreme samples are annotated.

### 2.3 Gene-regulatory-network analysis nominates SIRT6, ARNT, PHOX2B and CEBPD as SDHB-specific regulators

To identify the transcriptional drivers of these states, we constructed a gene-regulatory network with a gradient-boosting implementation of GRNBoost2 [27] (LightGBM; 55,839 sampled nuclei × 4,652 genes, 3.23 million TF–target edges), pruned it by cis-regulatory motif evidence (cisTarget v10, hg38 10 kb up/down rankings), and scored the resulting 156 regulons in all 156,573 chromaffin nuclei with AUCell [28,29] (Figure 4; Supplementary Tables S3, S4). Sample-level regulon activity separated SDHB tumors from all other genotypes: the top up-regulated regulons were SIRT6(+) (P = 1.3×10□□, FDR = 0.002), ARNT(+) (P = 1.5×10□□, FDR = 0.001), PHOX2B(+) (P = 2.1×10□□, FDR = 0.001) and CEBPD(+) (P = 5.1×10□□, FDR = 0.002), whereas EGR1(+), PDLIM5(+), TCF7L1(+) and ZFHX2(+) were specifically silenced (Figure 4). This quartet is mechanistically coherent: ARNT (HIF1β) is the obligatory dimerization partner of HIF1A/EPAS1 [30] and captures the pseudohypoxic signal at the level of transcriptional output (HIF1A/EPAS1 regulons themselves did not pass motif pruning, a known limitation of mRNA-level inference for post-translationally regulated factors); SIRT6 links succinate accumulation to chromatin repression of HIF-target genes [31]; PHOX2B is the master regulator of the sympathoadrenal lineage [32]; and CEBPD couples hypoxia to inflammatory-metabolic reprogramming [33]. In the exploratory SDHB metastasis-versus-primary contrast, five regulons—ZNF670(+), DLX2(+), PHOX2B(+), MYBL1(+) and FEV(+)—were elevated in metastases (all nominal P < 0.09; small samples), nominating candidate drivers of the dual-high compartment. As an orthogonal corroboration of pseudohypoxic output that does not depend on motif pruning, a curated 30-gene HIF-1/2 transcriptional-target score was highest in dual-high nuclei (median 0.155 vs -0.018 in intermediate cells; one-sided Mann–Whitney P = < 1×10□¹□), and per-sample mean HIF-target scores tracked the dual-high fraction across tumor samples (Spearman ρ = 0.36, P = 0.031, n = 36), most strongly within SDHB-deficient tumors (ρ = 0.87, P = 4.5×10⁻⁴, n = 11; Supplementary Table S19).

**Figure 4.**
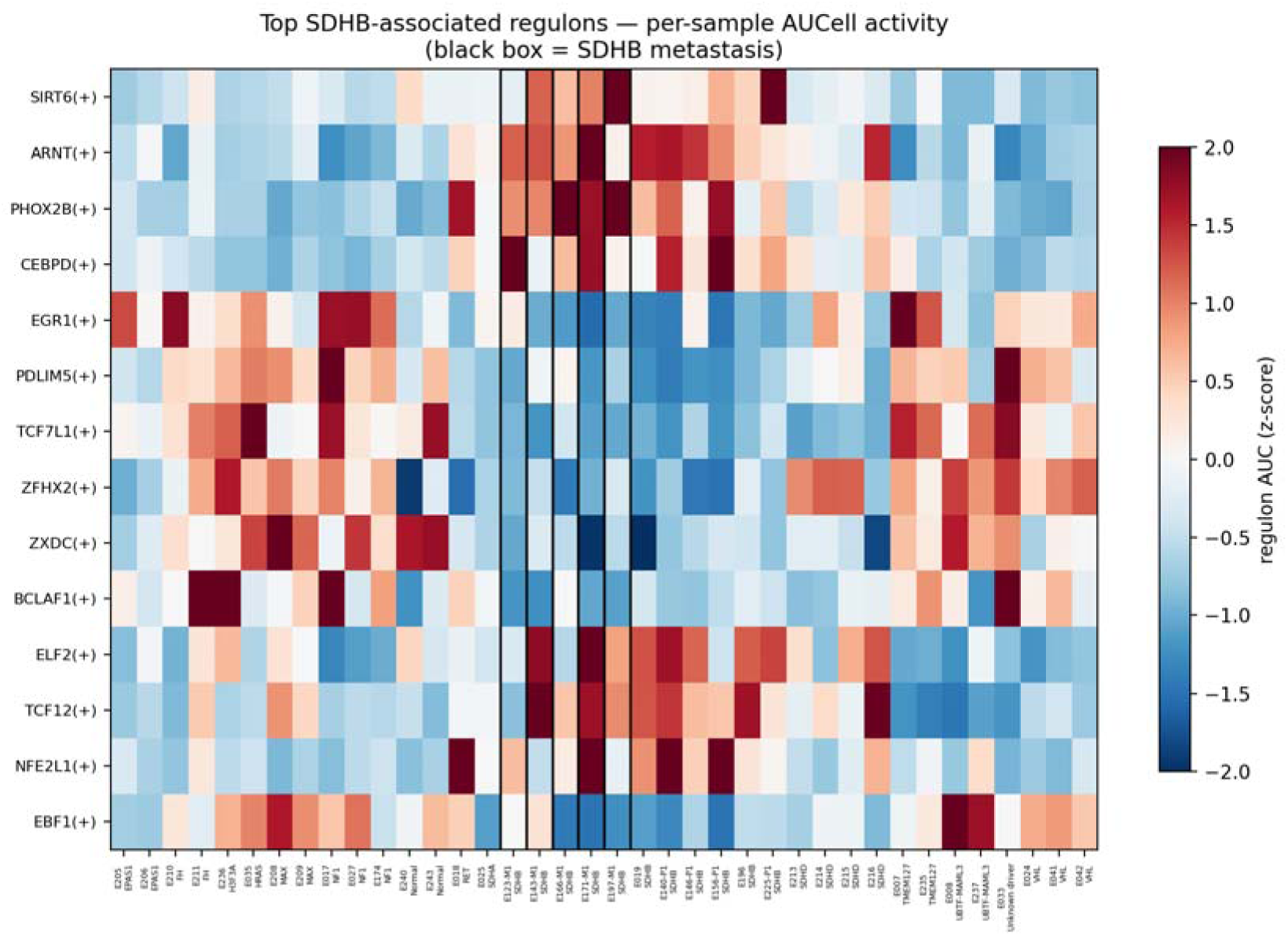
SDHB-associated regulons. Per-sample AUCell activity (row z-score) of the top SDHB-associated regulons; columns are samples (driver genotype indicated) and black boxes mark SDHB metastases. SIRT6(+), ARNT(+), PHOX2B(+) and CEBPD(+) are activated in SDHB tumors; EGR1(+), PDLIM5(+), TCF7L1(+) and ZFHX2(+) are silenced.

### 2.4 Communication analysis reveals an angiocrine dual-high→endothelial axis in SDHB tumors and ECM–integrin rewiring in metastases

We next mapped ligand–receptor communication between the four chromaffin metabolic states and six microenvironment cell types using LIANA [34,35] (rank-aggregate consensus of five methods). In SDHB versus non-SDHB tumors (14,230 interactions tested), the dual-high compartment showed selectively strengthened angiocrine output [36] toward endothelial cells—adrenomedullin ADM–RAMP2/RAMP3 and VEGFB–KDR—consistent with the hypervascular phenotype of SDHB-deficient PCPG (Figure 5A; Supplementary Table S5). The SDHB metastasis-versus-primary comparison (15,244 interactions) revealed a distinct program: collagen–integrin signaling from chromaffin cells to endothelium and macrophages (COL14A1–ITGA10/ITGA2 from dual-high cells; COL3A1/COL6A2–ITGA10 and CCN1–ITGB5/CAV1/ITGAM from SCLC) was broadly enhanced at metastatic sites, whereas midkine/pleiotrophin neurotrophic signaling (PTN–PTPRB; MDK/PTN–SDC/LRP1) was attenuated (Figure 5B; Supplementary Table S6). The emergence of a COL14A1–ITGA10 axis specifically from the dual-high compartment links the metabolic state defined in 2.2 to a pro-metastatic, matrix-remodeling communication program. Interaction-level Benjamini–Hochberg correction across all tested pairs confirmed the robustness of these axes: 11,573 of 14,230 interactions retained FDR < 0.05 in at least one group of the SDHB-versus-non-SDHB comparison and 11,861 of 15,244 in the metastases-versus-primaries comparison; among the sender→receiver entries of the key axes highlighted above, 58 of 58 and 68 of 68 respectively retained FDR < 0.05 in at least one group (Supplementary Table S20).

**Figure 5.**
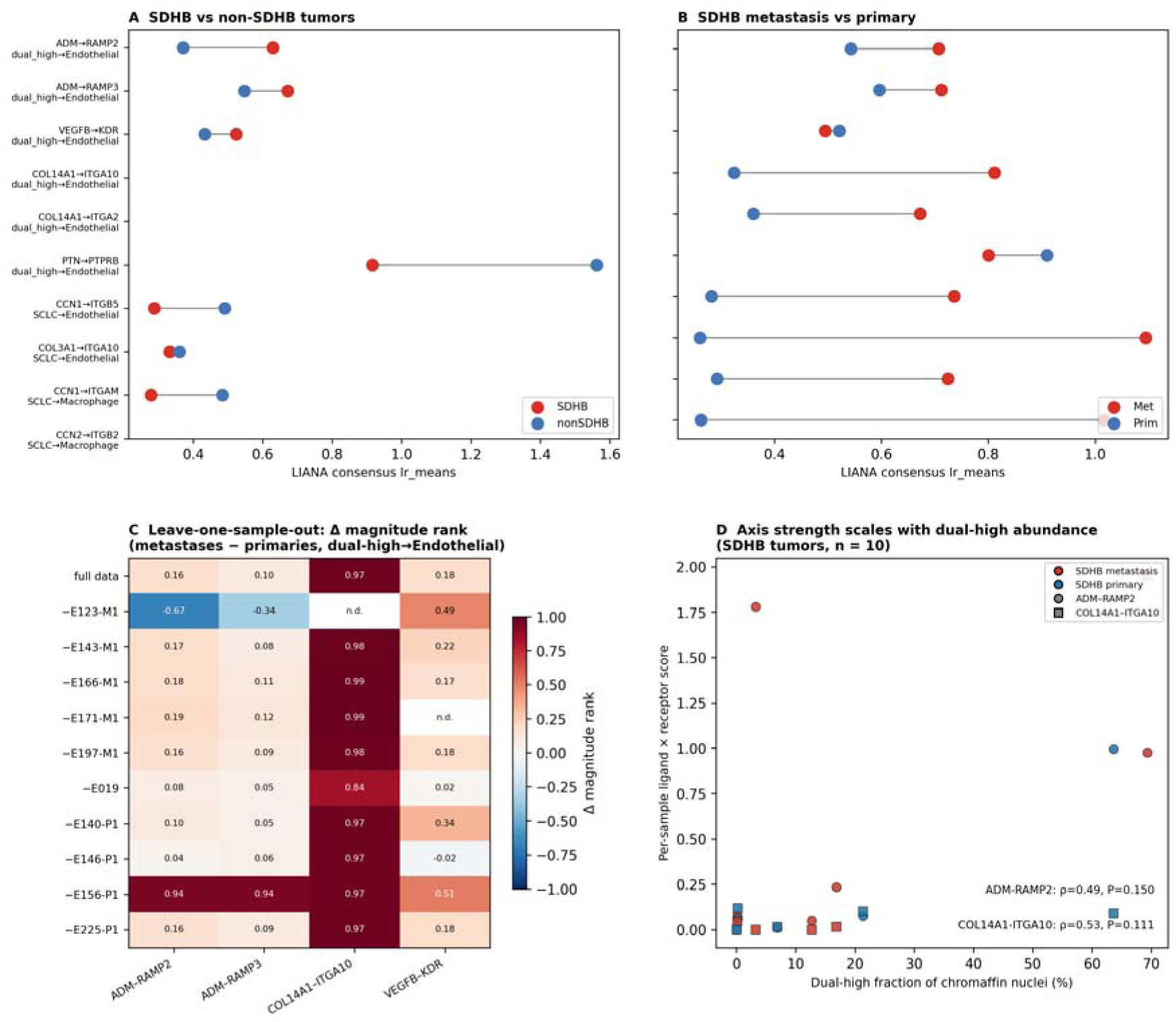
Differential ligand–receptor communication and its robustness. (A, B) Dumbbell plots of LIANA consensus interaction magnitude (lr_means) for key axes; red marks the disease group in each contrast. (A) SDHB vs non-SDHB tumors: strengthened angiocrine output from dual-high cells to endothelium (ADM– RAMP2/RAMP3, VEGFB–KDR). (B) SDHB metastases vs primaries: enhanced collagen–integrin signaling (COL14A1–ITGA10/ITGA2 from dual-high cells; COL3A1– ITGA10 and CCN1 axes from SCLC) and attenuated PTN–PTPRB neurotrophic signaling. (C) Leave-one-sample-out sensitivity analysis of the metastases-versus-primaries contrast: heat map of the Δ magnitude rank (primaries − metastases) for key dual-high→Endothelial pairs after removing each sample in turn; “n.d.” = pair not detected in the metastasis group after removal (below the expr_prop = 0.1 filter). COL14A1–ITGA10 retained Δ ≥ 0.97 in all re-runs in which it was detected; ADM– RAMP2 retained a positive Δ in nine of ten re-runs, reversing only when E123-M1 (69.4% dual-high nuclei) was removed. (D) Per-sample ligand × receptor product scores for ADM–RAMP2 and COL14A1–ITGA10 against the per-sample dual-high fraction in the 10 SDHB tumors (Spearman ρ = 0.49 and 0.53), showing that axis strength tracks dual-high abundance rather than metastatic status. SCLC, Schwann-cell-like cells.

Because dual-high fractions varied widely across samples (0.02–69.4%), we tested whether the metastasis-associated communication enhancement was driven by individual samples. In leave-one-sample-out re-runs of the metastases-versus-primaries contrast, the COL14A1–ITGA10 Δ magnitude rank remained ≥0.97 in every re-run in which the pair was detected, and ADM–RAMP2 retained a positive Δ rank in nine of ten re-runs (Figure 5C; Supplementary Tables S10–S12). Removing E123-M1—the metastasis with the largest dual-high pool (69.4%)—reversed the metastasis-side enrichment of ADM–RAMP2 (Δ = −0.67) and dropped COL14A1–ITGA10 below the detection filter, showing that axis strength tracks dual-high abundance rather than metastatic status per se. Consistent with this interpretation, per-sample ligand × receptor product scores for ADM–RAMP2 and COL14A1–ITGA10 correlated positively—though not significantly at the available sample size—with the per-sample dual-high fraction (Spearman ρ = 0.49 and 0.53, P = 0.15 and 0.11, n = 10; Figure 5D), and the highest-scoring sample overall was the dual-high-rich primary E156-P1 rather than a metastasis. A descriptive post-hoc power analysis (4.7) attributes these non-significant sample-level statistics to limited power rather than to absence of an effect: at the observed effect sizes, power is ≈0.39 for the SDHx-versus-non-SDHx dual-high contrast and ≈0.06 for the SDHB metastases-versus-primaries contrast. The communication program is therefore best regarded as an output of the dual-high state wherever it occurs, with metastases enriched for the state on average but with wide inter-sample heterogeneity (cross-cohort bulk confirmation in 2.5).

### 2.5 Cross-cohort bulk, methylome and protein-level validation

We projected the single-cell findings onto independent bulk cohorts by ssGSEA (53 gene sets: the top-50 dual-high markers, 50 SDHB-associated regulon target sets, and the two communication axes). In TCGA-PCPG (179 primary tumors), the dual-high→endothelial axis score was higher in SDHx-mutant tumors than in all other genotypes (FDR = 7.1×10□□) and sharply separated the transcriptomic C1 (pseudohypoxic) from C2 (kinase-like) consensus subtypes (P = 8.9×10□ ¹□ ; Figure 6A; Supplementary Table S8); the decontaminated dual-high 50-marker signature was itself higher in SDHx tumors (FDR = 0.006) and separated C1 from C2 (FDR = 5.1×10□□); and 29 SDHB-associated regulon target sets (plus the dual-high→endothelial axis) were validated with direction-consistent differences (FDR < 0.05). In GSE249273 [37] (53 paragangliomas enriched for pseudohypoxic genotypes), the same axis again distinguished pseudohypoxic from kinase-driven tumors (FDR < 10□□), the dual-high signature validated likewise (FDR = 0.036), the SCLC ECM/CCN1 axis validated likewise (FDR = 0.002), and 32 regulon sets replicated at FDR < 0.1 in the SDHx-versus-rest contrast, including CEBPD, PHOX2B, STAT3 and ARNT (Figure 6B; Supplementary Table S9). Directly supporting the abundance-dictates-output model of 3.4, ssGSEA scores of the dual-high signature correlated strongly with both communication-axis scores across tumors—in TCGA with the dual-high→endothelial and SCLC ECM/CCN1 axes (Spearman ρ = 0.60 and 0.61, both P < 10□ ¹□ , n = 179) and in GSE249273 (ρ = 0.56 and 0.69, P = 1.1×10 and 9.3×10□□, n = 53). In a third cohort, GSE19422 (84 primary PCC/PGL tumors [38]), which lacks genotype annotation and therefore serves as a genotype-agnostic dosage test, the same correlations replicated (dual-high→endothelial ρ = 0.61, P = 9.9×10 □¹□ ; SCLC ECM/CCN1 ρ = 0.49, P = 2.4×10□ ; n = 84; Supplementary Figure S3; Supplementary Table S16), and SDHB-associated regulon target sets showed direction-consistent correlations with the dual-high signature (strongest: STAT3, CEBPG and E2F3). Importantly, in the genotype-annotated cohorts the communication-axis scores were elevated across the whole pseudohypoxic cluster (VHL/EPAS1 included), indicating that the axis is licensed by genotype at the bulk level, whereas its strength is determined by the abundance of dual-high cells—which, as shown in 2.2, differed between metastases and primaries (median 12.7% vs 3.5%), albeit without reaching significance at the available sample size.

**Figure 6.**
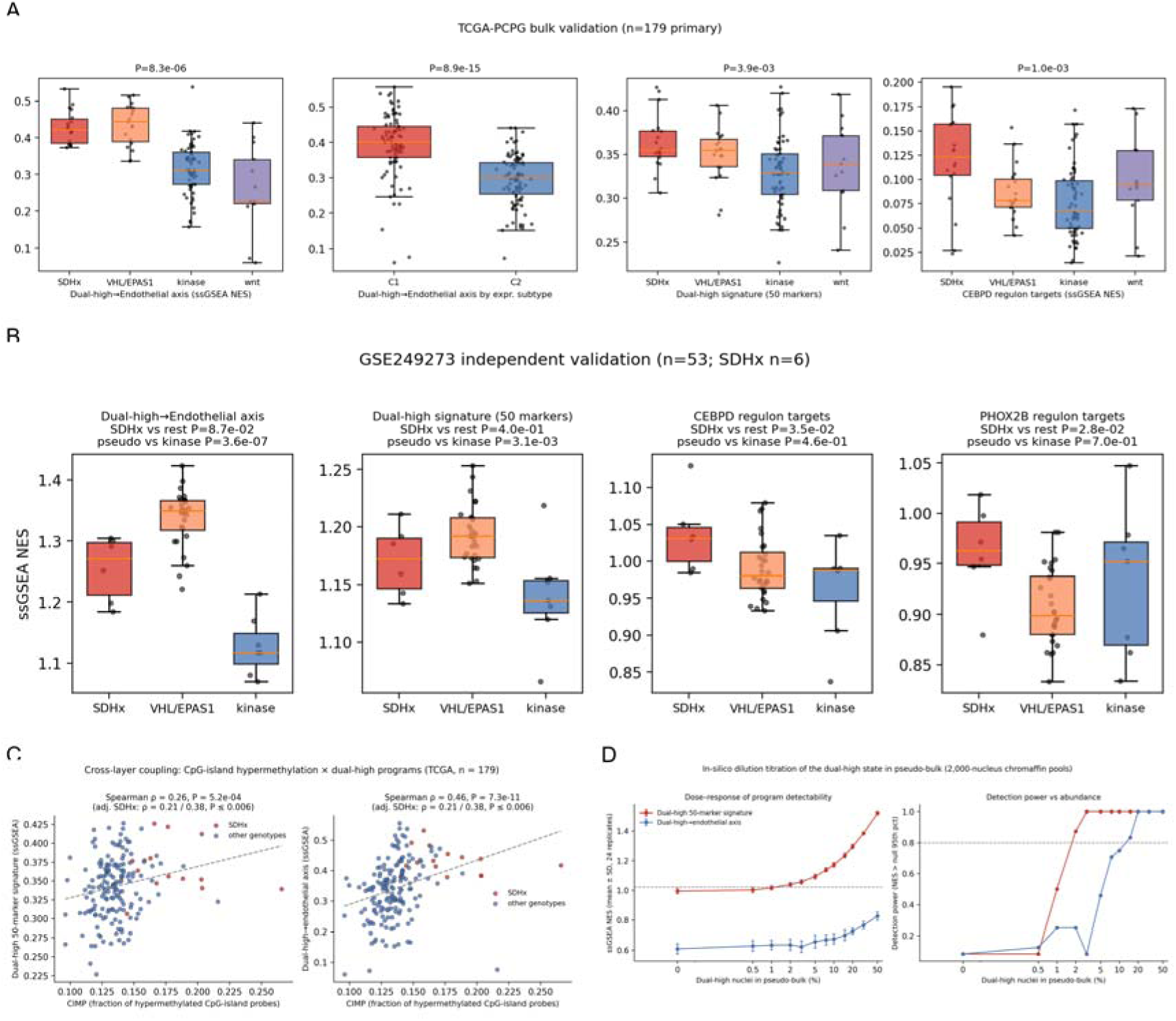
Bulk-cohort, methylome and in-silico validation. (A) TCGA-PCPG (n = 179 primary tumors), left to right: dual-high→endothelial axis score by genotype group (SDHx vs others, FDR = 7.1×10□□); axis score by transcriptomic consensus subtype (C1 vs C2, P = 8.9×10□ ¹□ ); dual-high 50-marker signature by genotype group (FDR = 0.006); CEBPD regulon target-set score by genotype group (FDR = 0.0015). Panel P values are raw two-sided Mann–Whitney; the text reports Benjamini–Hochberg FDR. (B) GSE249273 (n = 53): dual-high→endothelial axis, dual-high 50-marker signature, and CEBPD/PHOX2B regulon target-set scores by genotype group; panels annotate both the SDHx-vs-rest and the pseudohypoxic-(SDHx+VHL/EPAS1)-vs-kinase contrasts. (C) Cross-layer coupling in TCGA-PCPG (n = 179): CpG-island hypermethylator burden (CIMP; fraction of 450K island probes with β > 0.6) versus the dual-high 50-marker signature (left; Spearman ρ = 0.26, P = 5.2×10□□) and the dual-high→endothelial axis (right; ρ = 0.46, P = 7.3×10⁻¹¹); dashed lines are rank-based fits, and relationships persist after adjustment for SDHx status (partial ρ = 0.21 and 0.38). (D) In-silico dilution titration of the dual-high state in 2,000-nucleus chromaffin pseudo-bulks (24 replicates per fraction): ssGSEA score dose–response (left; dashed line marks the 95th percentile of the 0% null) and detection power (right; dashed line marks 80% power), giving a limit of detection of ≈2% for the dual-high signature and ≈15% for the dual-high→endothelial axis.

Two orthogonal molecular layers corroborated the program in the same tumors. First, coupling to the methylome layer that links SDHB loss to chromatin state ([20,39]): in the 179 TCGA tumors with matched 450K methylation, the CpG-island hypermethylator burden (CIMP [40]; fraction of island probes with β > 0.6) correlated with the dual-high→endothelial axis score (Spearman ρ = 0.46, P = 7.3×10⁻¹¹) and with the dual-high signature (ρ = 0.26, P = 5.2×10□□), persisting after rank-based adjustment for SDHx status (partial ρ = 0.38 and 0.21, P = 1.2×10□□ and 0.006, respectively; Figure 6C; Supplementary Table S14), although not within the small SDHx stratum alone (n = 15). Second, at the protein level (TCPA reverse-phase protein array, 80 TCGA-PCPG tumors, 219 antibodies [41]): caveolin-1 protein correlated with the dual-high→endothelial axis score (ρ = 0.56, P = 7.0×10□□), the endothelial marker CD31 and VEGFR2 protein correlated with the dual-high signature (ρ = 0.39, P = 3.6×10□□ and ρ = 0.34, P = 0.002), and caveolin-1 and fibronectin also tracked CIMP (ρ = 0.32 and 0.27; Supplementary Figure S4; Supplementary Table S15); carbonic anhydrase IX was not on the antibody panel, so hypoxia could not be read directly at the protein level.

Finally, we quantified the bulk-averaging argument by in-silico dilution titration (bulk-detection-limit titration, BDLT; 4.9): dual-high nuclei were admixed into 2,000-nucleus chromaffin pseudo-bulks at fractions from 0 to 50% (24 replicates per fraction) and the two bulk scores were recomputed. The dual-high signature crossed the detection threshold (95th percentile of the 0% null) with 80% power once dual-high nuclei exceeded ≈2% of the compartment, whereas the communication-axis score required ≈15% (Figure 6D; Supplementary Table S17). Non-SDHx tumors (median 0.3%) therefore sit below the detection limit of their own signature, and even dual-high-enriched SDHx tumors (median 3.6%) fall far short of the abundance needed for the axis to register in bulk. Consistent with the companion study [23], none of the single-cell-derived signatures robustly predicted metastatic events from primary-tumor bulk expression (six of 53 gene sets reached nominal significance but none survived FDR correction; n = 13 events), reinforcing that the metastatic program is carried by a minority cell state invisible to bulk averaging.

## 3. Discussion

### A dual-high metabolic state links SDHB biochemistry to metastatic behavior

The central finding of this study is a chromaffin cell state that is simultaneously hypoxia-high and OXPHOS-high—metabolically paradoxical at first sight, but mechanistically interpretable in SDHx deficiency: succinate-driven HIF stabilization enforces a hypoxia transcriptional program [16,42], while the truncated TCA cycle forces anaplerotic and respiratory adaptation that leaves OXPHOS gene expression partially engaged. The dual-high state was biased toward SDHx tumors—although not exclusive to them, as normal adrenal medulla is physiologically dual-high and one TMEM127-mutant tumor carried a large dual-high fraction—and its median abundance was higher in SDHB metastases than in primaries (12.7% vs 3.5%), albeit with wide inter-sample heterogeneity that precluded statistical significance at the available sample size (n = 5 vs 6, two-sided P = 0.66). Its decontaminated marker signature separated SDHx tumors from other genotypes in TCGA (FDR = 0.006) and pseudohypoxic from kinase-like tumors in both bulk cohorts (TCGA FDR = 5.1×10 ; GSE249273 FDR = 0.036). This positions dual-high abundance, rather than genotype alone, as a candidate cellular correlate of metastatic propensity—resolving why bulk primary-tumor transcriptomes fail to predict metastasis [23]: the relevant cells are too rare to move bulk averages.

#### A physiological configuration, aberrantly rewired

Importantly, the dual-high state is not tumor-specific: normal adrenal medulla carried sizeable dual-high fractions (11– 18%), exceeding the SDHx tumor median (3.6%). We therefore interpret dual-high not as a tumor-generated malignant state but as a physiological metabolic configuration of healthy, well-oxygenated chromaffin tissue that SDHx tumors aberrantly retain or expand—and, critically, rewire toward pro-metastatic communication. This framing reconciles the high dual-high abundance in normal medulla with the state’s metastatic association: what is pathological is not the state’s existence but its coupling to angiocrine and collagen–integrin output. It also clarifies the evidence hierarchy: state abundance is a sample-level variable (n = 5 vs 6) easily diluted by extreme inter-sample heterogeneity, whereas communication is a cell-level program with direction-consistent, bulk-validated support; the two should not be weighed equally.

#### A coherent regulon quartet downstream of succinate

The SDHB-specific regulons form a mechanistically connected set. ARNT is the obligatory HIF-α dimerization partner, and its regulon captures pseudohypoxic transcriptional output that mRNA-level inference of HIF1A/EPAS1 itself cannot (both are post-translationally regulated). SIRT6, an NAD+-dependent chromatin deacetylase, links the metabolic lesion to chromatin-level repression; CEBPD couples hypoxia to inflammatory-metabolic rewiring; and PHOX2B marks retention of sympathoadrenal lineage identity [43]. The coordinated activation of these four programs—together with silencing of the immediate-early regulator EGR1—suggests that SDHB tumors lock chromaffin cells into a developmentally primitive, stress-adapted regulatory configuration.

#### Communication axes as therapeutic entry points

The dual-high compartment’s angiocrine output (ADM–RAMP2/RAMP3, VEGFB–KDR) provides a cell-resolved explanation for the hypervascular phenotype of SDHB-deficient PCPG and nominates adrenomedullin—an established driver of tumor angiogenesis [44]—and its RAMP2-containing receptor complex [45] as a druggable candidate target; the clinical activity of the VEGFR-directed multikinase inhibitor sunitinib in progressive PCPG [46,47] supports vascular targeting in this disease. The collagen–integrin rewiring emitted by dual-high cells (COL14A1–ITGA10/ITGA2 [48]; CCN1–ITGB5/CAV1 [49]) mirrors ECM–integrin programs that promote invasion across cancer types [50] and, importantly in PCPG, EMT has been documented in SDHB-driven metastases [51]. The parallel attenuation of pleiotrophin/midkine neurotrophic signaling—both ligands modulate angiogenesis and tumor–stroma interactions [52]—suggests coordinated rewiring rather than isolated pathway changes. A survey of drug–gene interaction resources (DGIdb v5 [53]) maps these axes onto existing pharmacology (Supplementary Table S13): the VEGFB–KDR receptor is inhibited by multiple approved multi-kinase inhibitors (sunitinib, sorafenib, pazopanib, axitinib, lenvatinib, cabozantinib, vandetanib) and by the anti-VEGFR2 antibody ramucirumab; integrin-directed agents (cilengitide, abituzumab, intetumumab against ITGB5-containing complexes; vatelizumab against ITGA2) and the anti-CCN2 antibody pamrevlumab cover the ECM–integrin axes; and razuprotafib inhibits PTPRB. Because the COL14A1–ITGA10 axis originates specifically from dual-high cells, it directly couples the metabolic state to a pro-metastatic matrix-remodeling program.

#### Relationship to prior work

Zethoven et al. [21] performed microenvironment-focused signaling analysis (NATMI [54]) but did not resolve malignant-cell states; Flynn et al. [22] compared SDHB primaries and metastases at the multi-omic level but not through regulons or communication. Our contribution is orthogonal: a state-centered, mechanism-oriented dissection of the malignant compartment, with all key findings validated in independent bulk cohorts. Beyond the specific findings, the integrated atlas—156,573 CNV-verified chromaffin nuclei with per-nucleus activities of 156 regulons and group-resolved communication maps—together with the dilution-titration workflow provides a reusable resource: a reference for future PCPG single-cell studies and a transferable template for quantifying when a minority cell state becomes visible to bulk profiling.

#### A cell-state dosage model, and its place in our companion series

That the metastases-versus-primaries communication contrast rests on abundance differences— and disappears when the dual-high-poorest metastasis is removed—might superficially read as a negative result. We argue the opposite: it demonstrates that the communication program is an output of a cell state, not an intrinsic property of metastatic tissue, and it does so through a sensitivity analysis that most descriptive communication studies omit. The model is corroborated across scales and molecular layers: per-sample axis scores track dual-high fractions in the single-cell cohort; bulk ssGSEA scores of the dual-high signature correlate with both communication-axis scores in three independent cohorts (ρ = 0.49–0.69); the correlation persists at the protein level, where caveolin-1, CD31 and VEGFR2 protein abundances track the axis and signature (n = 80); and the axis couples to the CpG-island hypermethylator burden in the same tumors (ρ = 0.46, robust to genotype adjustment). Our dilution titration (BDLT) converts “invisible to bulk averaging” from a qualitative argument into a quantitative threshold: the state’s own signature becomes detectable only above ≈2% of the chromaffin compartment, and its communication output only above ≈15%— bracketing the observed abundance range (non-SDHx median 0.3%; SDHx median 3.6%). This dosage model also closes the methodological triangle with our companion studies [23,39]: the bulk-transcriptome study showed that a validated diagnostic expression signature cannot discriminate the GDC ‘malignant’ label (AUC = 0.52) and that the clinical endpoint itself is noisy; the methylome study localizes the genotype– phenotype link to the SDH-associated hypermethylator layer; and the present study supplies the cellular mechanism—a minority, dosage-dependent chromaffin state whose communication output is invisible to bulk averaging—while coupling that hypermethylator layer directly to the cellular program. Throughout, we treat the single-nucleus contrasts as hypothesis-generating given the small metastatic series; the dosage relationship itself is established at bulk scale in three independent cohorts.

#### Limitations

First, metastasis-associated contrasts rest on five SDHB metastases and six SDHB primaries; effect directions were consistent and bulk-validated, but the dual-high abundance contrast itself did not reach significance (P = 0.66). A descriptive post-hoc power analysis (4.7) shows these comparisons are underpowered rather than null—power ≈0.39 for the SDHx-versus-non-SDHx contrast at the observed medium effect (d = 0.575; ≈48 per group would be needed for 80% power) and ≈0.06 for the metastases-versus-primaries contrast—so the single-cell cohort serves as a hypothesis-generating resource, with the dosage relationship established at the bulk scale (n = 179, 53 and 84). Larger metastatic series are needed. Second, regulon and communication inference is expression-based; HIF1A/EPAS1 regulons did not survive motif pruning, a known blind spot for post-translationally regulated factors, and was mitigated by the ARNT readout. The protein-level support rests on 80 tumors and a 219-antibody panel that lacks carbonic anhydrase IX, and the dilution titration models the chromaffin compartment only—pseudo-bulk aggregation carries its own documented caveats [55]—its detection limits are therefore optimistic lower bounds relative to whole-tissue bulk. Third, ligand–receptor inference is predictive [56] and does not establish functional causality. A concrete spatial validation follows directly from the dosage model: multiplex imaging of SDHB primary–metastasis pairs co-staining COL14A1 and ITGA10 with dual-high markers (CALCA, ALDOA) and endothelium (CD31) should show axis activity concentrated around dual-high-rich niches in both primaries and metastases—whereas a metastasis-intrinsic model predicts restriction to metastatic sections. Perturbation of the ADM–RAMP2 or COL14A1–ITGA10 axes in SDHB-deficient cell models would then test causality. Fourth, the TCGA metastasis endpoint (new tumor event) is noisy, as documented in our companion study [23]; we therefore treated bulk metastasis associations as supportive only.

## Conclusions

Single-nucleus dissection of PCPG reveals an SDHx-biased, metabolically hybrid dual-high chromaffin state whose communication output scales with the abundance of the state rather than with metastatic identity—the state is more abundant in metastases on average, but with wide heterogeneity—driven by a coherent SIRT6–ARNT–PHOX2B–CEBPD regulatory module and wired to the microenvironment through druggable angiocrine and ECM–integrin axes. These findings reframe PCPG metastasis as a minority-cell-state dosage problem and provide concrete molecular hypotheses for therapeutic targeting.

## 4. Methods

### 4.1 Data sources and single-nucleus preprocessing

Single-nucleus RNA-seq data were obtained from the two largest published PCPG resources: the Zethoven cohort (29 PCPG tumors spanning 15 driver genotypes plus 2 normal adrenal medulla samples [21]) and the Flynn cohort of SDHB-deficient PCPG (4 primary tumors and 5 metastases from distinct patients [22]). The harmonized Seurat object [57] with curated cell-type annotations (celltype2) was used as the analysis starting point. Chromaffin-lineage (n = 156,573; 149,521 tumor-derived, hereafter “malignant”, and 7,052 normal-adrenal-medulla nuclei) and microenvironment (endothelial, fibroblast, macrophage, T/NK, Schwann-cell-like, smooth muscle; n = 28,481) compartments were exported to Scanpy (v1.12.6) for downstream analysis. Sample-level metadata (driver genotype, tissue type, TERT/ATRX status) were reconciled across both studies from the respective supplementary tables; the sample E019 shared by both studies was retained once.

### 4.2 Copy-number inference

Somatic copy-number variation was inferred with infercnvpy (v0.6.1), an implementation of the inferCNV approach [58,59], using protein-coding genes with GENCODE v44 coordinates [60] on chromosomes 1–22 and X. Log-normalized counts (normalize_total, target sum 10□ ; log1p) of chromaffin nuclei were processed with normal adrenal medulla nuclei (E240, E243; n = 7,052) as the reference. The inferCNV core was executed in single-process blocks of 5,000 cells (window 250, step 10, dynamic threshold 1.5) for Windows compatibility. CNV scores were computed after CNV-space Leiden clustering [61], and per-sample mean CNV profiles were aggregated for visualization. Per-sample mean CNV burden was compared between SDHB metastases and SDHB primaries with a two-sided Mann–Whitney U test.

### 4.3 Metabolic-state scoring and the dual-high state

Each chromaffin nucleus was scored for the MSigDB Hallmark Hypoxia (n = 200) and Hallmark Oxidative Phosphorylation (n = 200) gene sets using scanpy.tl.score_genes [62] on the full expression matrix before HVG subsetting. Cells in the top quartile of both scores were designated “dual-high”; top-quartile hypoxia-only and OXPHOS-only cells were designated hypoxic and oxphos states, respectively, with the remainder as intermediate. Dual-high marker genes were identified by Wilcoxon rank-sum test (dual-high vs all other chromaffin cells; adj. P < 0.05 and logFC > 0.5). To obtain a bulk-projectable signature, markers were further required to be detected in ≥10% of dual-high nuclei at ≥2-fold the detection rate of other chromaffin cells, and immunoglobulin genes, non-chromaffin lineage markers (e.g. CD68, CD79A/B, CD3D/E/G), mitochondrial- and ribosomal-encoded genes, and uncharacterized, antisense or intergenic transcripts were excluded; the top 50 remaining markers by logFC constituted the bulk-projection signature (Supplementary Table S2, with per-gene exclusion reasons). Per-sample state fractions were compared between groups (SDHx vs non-SDHx tumors; SDHB metastases vs primaries, including all six SDHB primary samples; the head-and-neck sample E196 was retained here and excluded only from the communication contrasts in 4.5) with two-sided Mann–Whitney U tests. To identify genes specific to the hybrid state rather than shared with either single-program state, dual-high nuclei were separately contrasted against hypoxic-only and against OXPHOS-only nuclei (Wilcoxon rank-sum on log-normalized counts, Benjamini–Hochberg correction); genes with adj. P < 0.05 and logFC > 0.25 in both contrasts were designated dual-high-specific and tested for over-representation across MSigDB Hallmark gene sets (gseapy over-representation analysis, all 32,025 detected genes as background; Supplementary Table S18).

### 4.4 Gene-regulatory-network inference and regulon activity

A gene-regulatory network was inferred with a gradient-boosting implementation equivalent to GRNBoost2: for each of 4,652 genes (3,000 highly variable genes□1,758 expressed transcription factors), an LGBMRegressor (200 estimators, learning rate 0.05, 31 leaves, feature/subsample 0.8) predicted the target gene’s expression from all TF expression values, and split-gain importances defined edge weights. Inference used ≤1,500 randomly sampled nuclei per sample (55,839 nuclei total; seed 42) on log-normalized counts, parallelized across 10 workers with incremental checkpointing. Co-expression modules were derived from the 3,227,673 edges with pySCENIC (v0.12.1) modules_from_adjacencies (all-cell Pearson correlation), and pruned against cisTarget v10 motif rankings [63] (hg38, 10 kb around TSS; motifs-v10nr_clust-nr.hgnc-m0.001-o0.0) using the AUC-first implementation (rank threshold 1,500; AUC threshold 0.05; NES threshold 3.0), yielding 156 regulons. Regulon activity was scored per nucleus with AUCell and aggregated per sample. Group comparisons (SDHB vs other genotypes; SDHB metastases vs primaries) used two-sided Mann–Whitney U tests at sample level with Benjamini–Hochberg correction. As a motif-pruning-independent readout of HIF transcriptional output, a curated set of 30 canonical HIF-1/2 target genes (VEGFA, SLC2A1, HK1, HK2, GPI, ALDOA, PGK1, ENO1, ENO2, LDHA, PDK1, PDK3, BNIP3, BNIP3L, CA9, EGLN1, EGLN3, EPO, NDRG1, ADM, SERPINE1, CXCR4, TFRC, ANGPTL4, LOX, MIF, DDIT4, VEGFB, HILPDA and ANKRD37) was scored per nucleus with scanpy.tl.score_genes on log-normalized counts; scores were compared between metabolic states (one-sided Mann–Whitney U) and per-sample mean scores were correlated with per-sample dual-high fractions across tumor samples (Spearman; Supplementary Table S19).

### 4.5 Cell–cell communication analysis

Ligand–receptor communication was quantified with LIANA (v2.1.2, rank-aggregate consensus) on the combined chromaffin (annotated by metabolic state) and microenvironment object using the OmniPath consensus resource [64], the consensus spanning five complementary inference frameworks including CellPhoneDB-style permutation testing [65]. Two contrasts were performed: SDHB (n = 10 samples) vs non-SDHB tumors, and SDHB metastases (n = 5) vs SDHB primaries (n = 5); the head-and-neck paraganglioma sample E196 was excluded from both communication contrasts. Differential communication was assessed on consensus magnitude (lr_means) and specificity ranks; interactions significant (specificity rank < 0.05) in at least one group were retained for delta-magnitude ranking. To assess robustness to sample composition, the metastases-versus-primaries contrast was repeated ten times, leaving out each contributing sample in turn, and the Δ magnitude ranks of the key dual-high→endothelial pairs were tracked. In addition, per-sample communication strength was approximated by the product of mean ligand expression in dual-high cells and mean receptor expression in endothelial cells (log-normalized scale); these scores were compared between metastases and primaries at the sample level (two-sided Mann–Whitney U) and correlated with the per-sample dual-high fraction (Spearman). Drug–gene interactions for the communication-axis genes were surveyed with DGIdb v5 [53] via the GraphQL API, retaining approved drugs and inhibitor/antagonist-class investigational agents. As a confirmatory analysis, the CellPhoneDB permutation P values of all tested interactions were corrected within each group of both contrasts with the Benjamini–Hochberg procedure, and interaction-level FDRs for the key axes were tabulated (Supplementary Table S20).

### 4.6 Bulk-cohort and cross-layer validation

Fifty-three gene sets (top-50 dual-high markers; 50 SDHB-associated regulon target sets; the dual-high→endothelial axis [ADM, RAMP2, RAMP3, ACKR3, VEGFB, KDR, COL14A1, ITGA10, ITGA2, PTN, PTPRB]; the SCLC ECM/CCN1 axis [CCN1, CCN2, ITGB5, CAV1, ITGAM, ITGB2, COL3A1, COL6A2, THBS1, ITGA6]) were projected by ssGSEA [66,67] as implemented in GSEApy v1.3.2 [68] (permutation_num = 0, scale = TRUE) onto (i) TCGA-PCPG primary tumors (n = 179; UCSC Xena HiSeqV2 PANCAN [69,70]), with genotype from the curated Zethoven annotation [21] (germline-inclusive), transcriptomic consensus subtype (C1/C2), and new-tumor-event status from the GDC clinical matrix [71]; (ii) GSE249273 (n = 53; STAR [72] ReadsPerGene counts assembled from GEO [73] supplementary files, CPM + log2); and (iii) GSE19422 ([38]; n = 84 primary tumors; Agilent-014850 two-color log-ratio matrices from GEO, gene-collapsed; genotype annotation is not available for this cohort, so it was used only for genotype-agnostic correlation analyses). Group differences were tested by two-sided Mann–Whitney U tests with Benjamini–Hochberg correction; cross-cohort signature–axis correlations used two-sided Spearman tests. For methylome coupling, TCGA-PCPG 450K methylation β values (GDC) were summarized per tumor as the CpG-island hypermethylator (CIMP) burden—the fraction of CpG-island probes with β > 0.6, as defined in the companion methylation study [39]—and correlated (Spearman) with ssGSEA scores in the 179 tumors with matched data, with a rank-based partial correlation adjusting for SDHx status.

### 4.7 Post-hoc power analysis

To contextualize the non-significant sample-level comparisons, we performed a descriptive post-hoc power analysis on the per-sample dual-high fractions. Effect sizes were summarized as Cohen’s d (pooled standard deviation) and Cliff’s δ; power was computed analytically for the two-sample t contrast at two-sided α = 0.05 under the non-central t distribution, and the per-group sample size required for 80% power was obtained by root-finding. For the SDHx (n = 16) versus non-SDHx (n = 20) comparison, the observed effect was medium (d = 0.575; Cliff’s δ = 0.34) but the achieved power was only ≈0.39, with ≈48 samples per group required for 80% power. For the SDHB metastases (n = 5) versus primaries (n = 6) comparison, the observed effect was small (Cliff’s δ = 0.20) and power was ≈0.06. This analysis is descriptive and is not a substitute for a powered confirmatory cohort.

### 4.8 Protein-level validation (RPPA)

Reverse-phase protein array data for TCGA-PCPG (TCPA [74] level-3 replicate-based normalized data for 219 antibodies; 80 primary tumors after collapsing to patient level [41]) were obtained via UCSC Xena (TCGA.PCPG.sampleMap/RPPA). Antibodies overlapping the communication axes or their cell-type context were pre-specified (VEGFR2 [KDR], CD49b [ITGA2], CD31 [PECAM1], collagen VI, caveolin-1 [CAV1], fibronectin); protein abundances were correlated (two-sided Spearman) with the ssGSEA scores of 4.6 and with the CIMP burden in matched tumors. Carbonic anhydrase IX is not present on this antibody panel and could therefore not be evaluated.

### 4.9 In-silico dilution titration (bulk-detection-limit titration, BDLT)

To quantify the detectability of the dual-high program under bulk averaging, we devised a four-step workflow: (i) construct 2,000-nucleus pseudo-bulks from the chromaffin single-nucleus matrix; (ii) admix dual-high nuclei at graded fractions (0–50%); (iii) define the detection threshold as the 95th percentile of the 0% null across 24 replicates per fraction; and (iv) report the limit of detection at 80% power (LOD80). Pseudo-bulks—an established device for modeling bulk-like aggregation of single-cell data [75]—were simulated from the raw-count chromaffin matrix (32,025 genes × 156,573 nuclei). For each dual-high fraction f□{0, 0.005, 0.01, 0.02, 0.03, 0.05, 0.075, 0.10, 0.15, 0.20, 0.30, 0.50}, 24 independent pools of 2,000 nuclei were drawn (f × 2,000 dual-high nuclei plus 2,000 − f × 2,000 other chromaffin nuclei, sampled without replacement; seed 2026), counts were summed per pool, converted to log2 CPM, and scored by ssGSEA as in 4.6. The detection threshold was the 95th percentile of the f = 0 null distribution, detection power was the fraction of replicates exceeding it, and the limit of detection (LOD80) was the smallest fraction reaching 80% power. The simulation models the chromaffin compartment only; stromal and immune dilution in real bulk would raise the LOD further, so reported values are optimistic lower bounds.

### 4.10 Software and reproducibility

All analyses were run in Python 3.12 (scanpy 1.12.6, pyscenic 0.12.1, liana 2.1.2, infercnvpy 0.6.1, lightgbm 4.7.0, gseapy 1.3.2) on Windows. The complete pipeline (scripts step25–step81), all intermediate matrices, and per-run logs are deposited with the manuscript; the LightGBM GRN, cisTarget pruning and AUCell stages carry deterministic seeds and checkpoint files for exact reproduction.

## Declarations

### Ethics approval and consent to participate

This study re-analyzed publicly available, de-identified datasets (single-nucleus RNA-seq data of Zethoven et al. and Flynn et al. via the European Genome-Phenome Archive under approved data-access applications; TCGA-PCPG via UCSC Xena; GEO dataset GSE249273). No new human or animal data were generated.

### Consent for publication

Not applicable.

### Availability of data and materials

All datasets analyzed in this study are publicly available: Zethoven cohort single-nucleus and bulk RNA-seq from EGA (EGAS00001005861 / EGAD00001008403, restricted access via the University of Melbourne DAC); Flynn cohort processed data package from Figshare (https://doi.org/10.6084/m9.figshare.25792479); TCGA-PCPG expression, 450K methylation, RPPA proteomics and clinical data from UCSC Xena (https://xenabrowser.net); GSE249273 and GSE19422 from GEO (https://www.ncbi.nlm.nih.gov/geo/). The complete analysis pipeline, intermediate matrices, and per-run logs accompany the manuscript.

### Authors’ contributions

D.C. and H.Y. conceived and designed the study. D.C. and X.-Y.M. performed the bioinformatic analyses. Y.K. curated the data and validated the results. D.C. drafted the manuscript. All authors read and approved the final manuscript.

## Acknowledgements

The authors thank the contributors of the TCGA Research Network, the investigators of the Zethoven and Flynn studies for making their single-nucleus data accessible, and the depositors of GEO dataset GSE249273.

## Supplementary figure legends

**Figure S1. Per-sample metabolic-state composition of the chromaffin compartment.** Stacked fractions of hypoxic, dual-high, OXPHOS and intermediate nuclei for all 38 samples (31 Zethoven tumors + 2 normal adrenal medullae + 9 Flynn SDHB-deficient tumors), grouped by driver-genotype category (pseudohypoxic, kinase-signaling/other, normal medulla). Samples are ordered by hypoxic fraction within each category.

**Figure S2. Dual-high abundance across genotype groups.** Per-sample dual-high fractions of chromaffin nuclei in normal adrenal medulla (n = 2), SDHx-mutant tumors (n = 16), VHL/EPAS1-mutant tumors (n = 5), FH-mutant tumors (n = 2), and kinase-signaling/Wnt/other tumors (n = 13), with group medians. Normal medulla is physiologically dual-high-rich (median 14.6%), SDHx tumors are biased toward higher fractions than non-SDHx tumors (median 3.6% vs 0.3%, two-sided P = 0.089), and individual outliers occur across genotypes (e.g., the TMEM127-mutant tumor E235 at 47.6%).

**Figure S3. Third-cohort replication of the signature–axis dosage relationship (GSE19422, n = 84 primary tumors).** ssGSEA scores of the dual-high 50-marker signature versus the dual-high→endothelial axis (left; Spearman ρ = 0.61, P = 9.9×10□ ¹□ ) and the SCLC ECM/CCN1 axis (right; ρ = 0.49, P = 2.4×10□□). Genotype annotation is not available for this cohort; it is used as a genotype-agnostic dosage test.

**Figure S4. Protein-level (RPPA) validation in TCGA-PCPG (n = 80).** Reverse-phase protein array abundances of VEGFR2 (top), CD49b/ITGA2 (middle) and CD31 (bottom) versus ssGSEA scores of the dual-high 50-marker signature (left) and the dual-high→endothelial axis (right); SDHx-mutant tumors in red. Spearman correlations: VEGFR2 ρ = 0.34 (P = 0.002) and 0.19 (n.s.); CD49b ρ = 0.33 (P = 0.003) and 0.08 (n.s.); CD31 ρ = 0.39 (P = 3.6×10□□ ) and 0.17 (n.s.). The strongest protein-level correlate was caveolin-1 (ρ = 0.56 with the axis, P = 7.0×10□□; Supplementary Table S15). Supplementary material: Supplementary_Tables.xlsx (Tables S1–S20) and Supplementary Figures S1–S4 accompany this manuscript.

