## Supplementary figures and images for "A dual-metabolic chromaffin state dictates angiocrine and ECM communication in SDHB-deficient pheochromocytoma/paraganglioma"

### Supplementary Figure S1

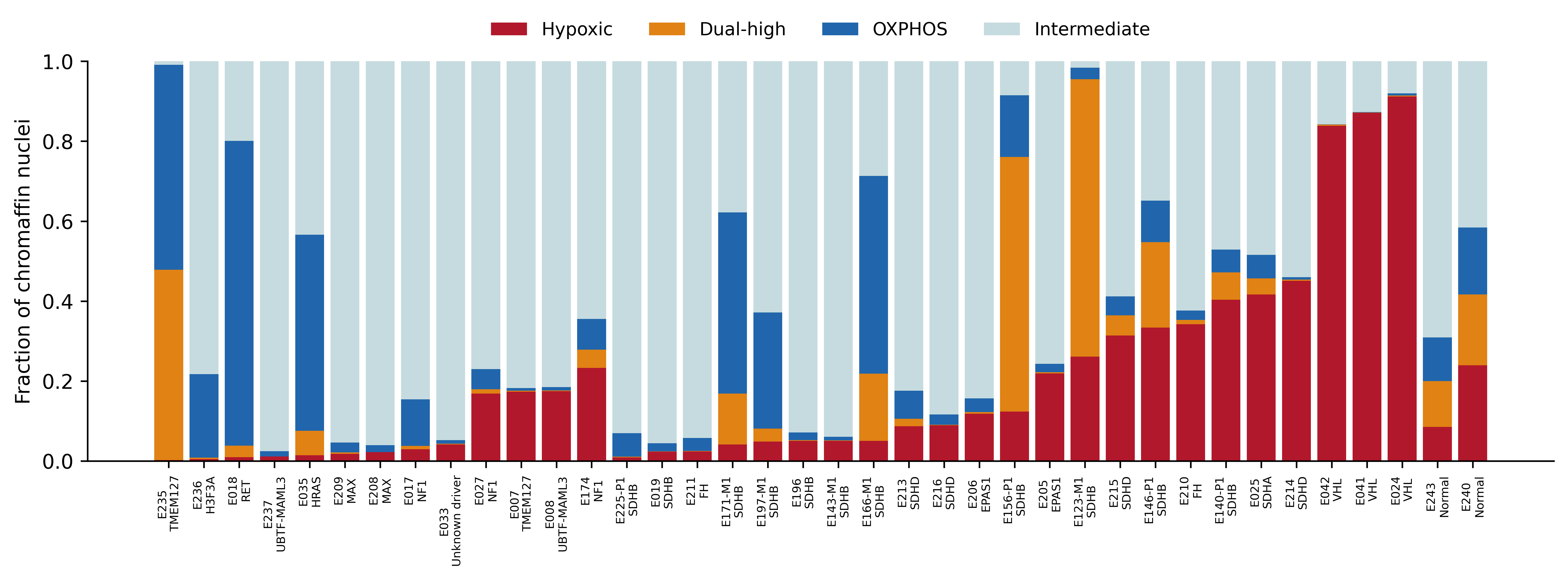

### Supplementary Figure S2

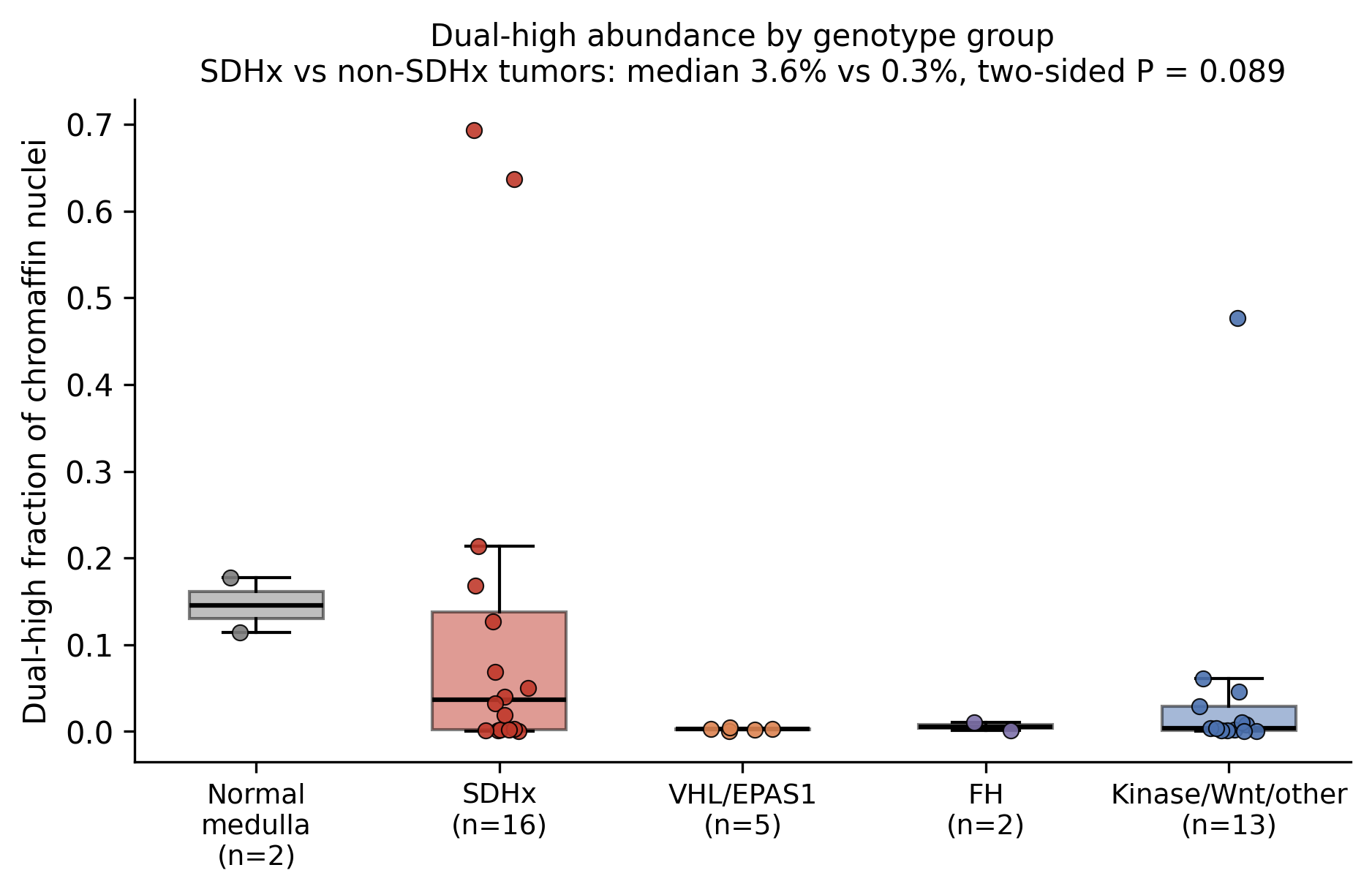

### Supplementary Figure S3

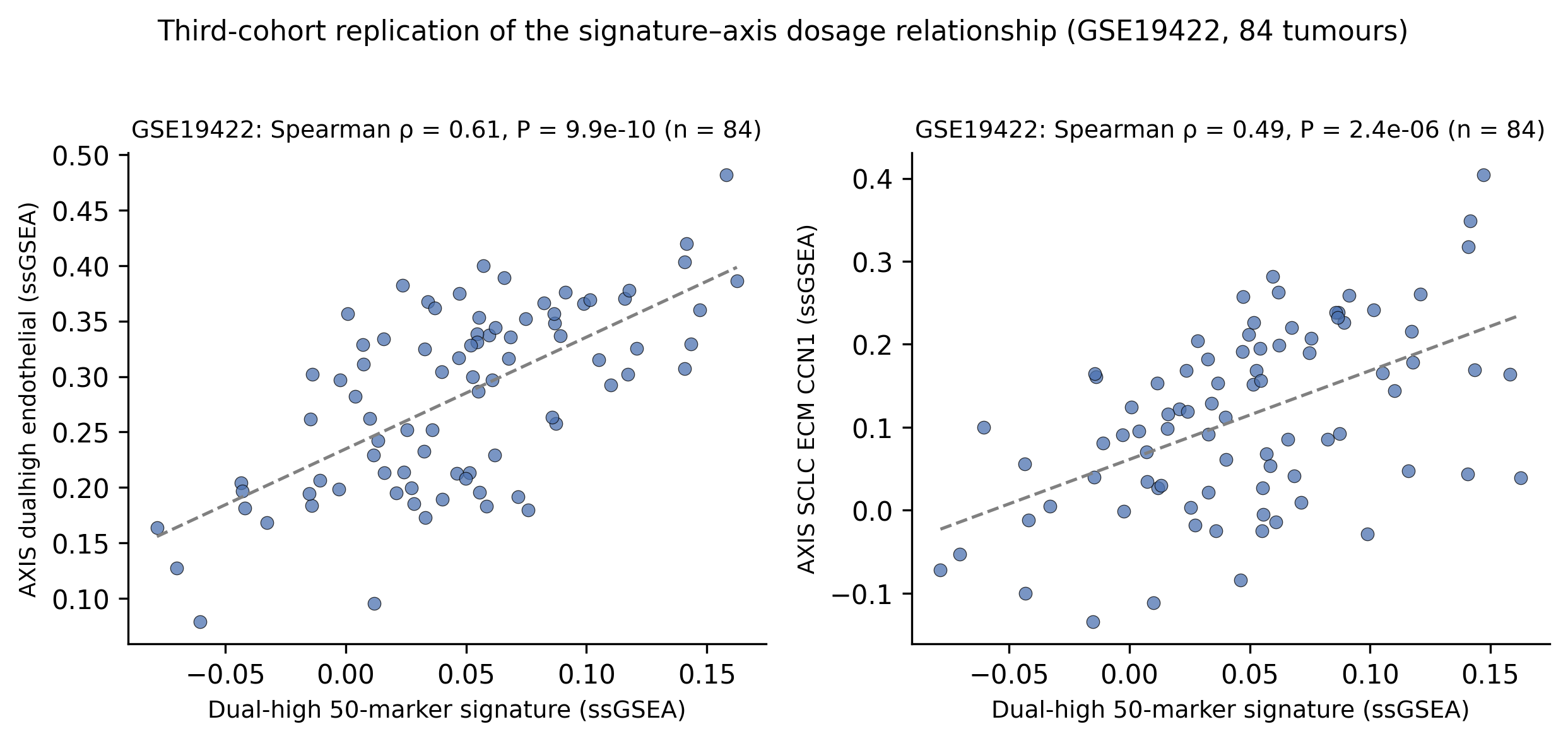

### Supplementary Figure S4

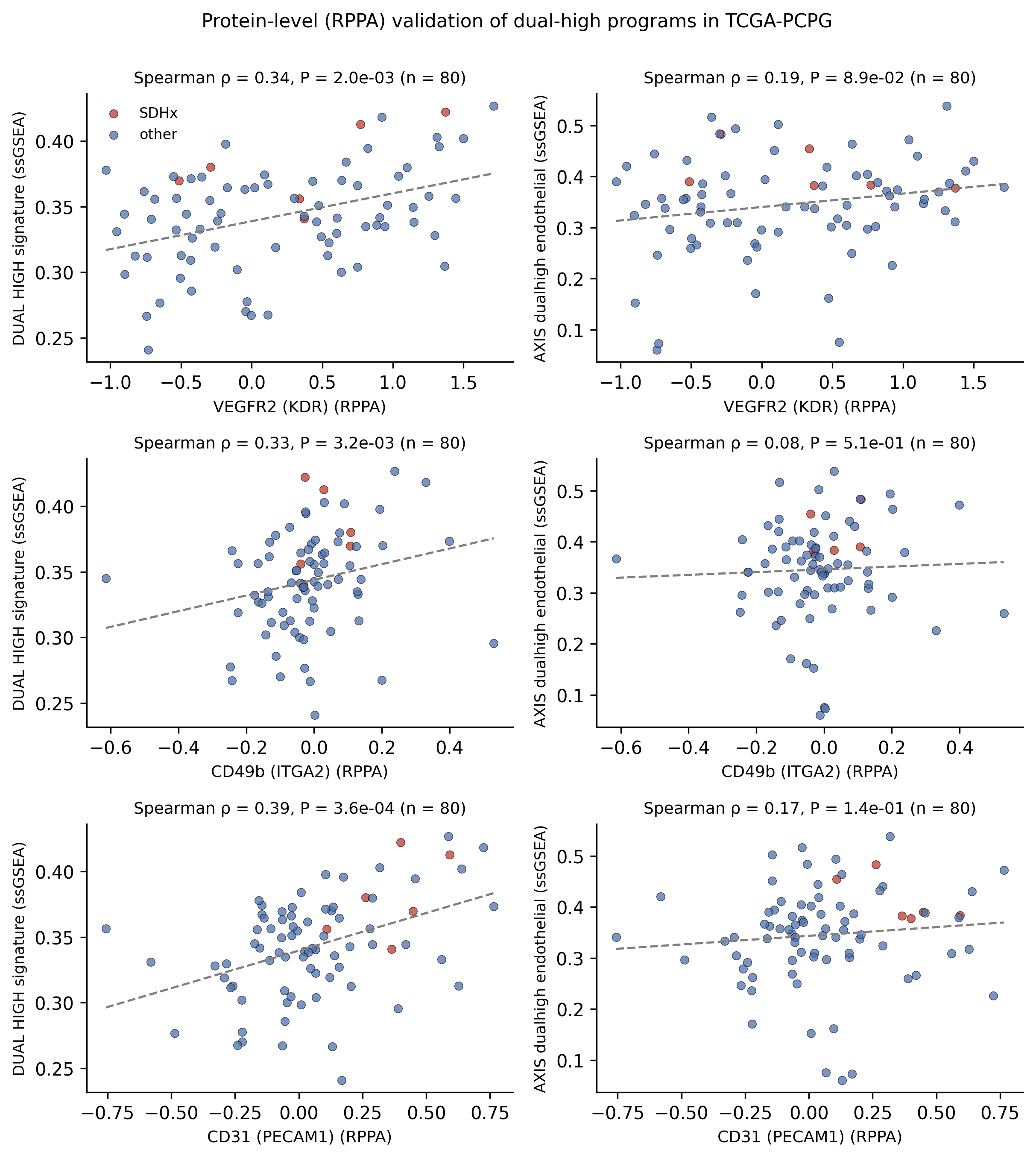
